# Incorporating violation events into decision models reveals structured behavioral dynamics and improves prediction

**DOI:** 10.64898/2026.12.15.774391

**Authors:** Jessica Breda, Athena Akrami, Jonathan Pillow, Carlos Brody

## Abstract

In decision-making tasks that involve a voluntary “fixation period” during which animals hold still for an experimenter-instructed period of time, animals frequently exhibit “violations”, in which they abort a trial by prematurely breaking fixation. Researchers commonly discard these trials and analyze only the trials on which animals make a valid choice. However, this practice may overlook a critical component of animal decision-making, particularly in tasks with substantial violation rates. Here, we investigate the relationship between violations and task performance by examining the statistical structure of violation events in rats performing a two-choice decision-making task. Using behavioral data from rats engaged in an auditory Parametric Working Memory task, we found that violations comprise approximately 17% of trials, cluster in time, and correlate with worse task performance. We developed a statistical model for this behavior by extending a standard binary logistic regression to a multinomial model with three options. Our model revealed that recent violation history strongly predicted future violations. Moreover, recent violations impaired subsequent task performance by reducing stimulus sensitivity. Finally, explicitly modeling violations yielded better predictive performance on binary left and right choices. These findings highlight the behavioral importance of violation trials and demonstrate that modeling these events yields deeper insights into the dynamics of decision-making and task engagement.

## Introduction

Understanding the factors that shape decision-making is a central aim in neuroscience, as it offers a window into which features are encoded, integrated, and acted upon by the brain. Formal behavioral models offer a principled way to quantify how stimuli and internal variables shape a subject’s choice. Moreover, these models can guide neural analyses by clarifying which features are behaviorally relevant.

In the context of perceptual decision-making tasks, a common approach has been to model binary choices, e.g., “left” versus “right” responses, using binary psychophysical models such as the Bernoulli generalized linear model (GLM). In a Parametric Working Memory (PWM) task, for instance, rats compare the loudness of two serially presented auditory stimuli, and report their decision at lateral ports [1]. Results from binary models have revealed significant effects of both stimulus features and trial history, including prior stimuli, choices, and outcomes. And, these effects can evolve over training [1, 2].

However, such models commonly ignore a substantial class of trials: violations, in which the animal initiates a trial but prematurely aborts it by breaking fixation before the allowed response period. Violations account for approximately 15–30% of trials depending on the task and species [1, 3–9]. And, despite their prevalence, violations are rarely modeled or systematically analyzed. Yet, recent studies indicate that violations are behaviorally and neurophysiologically meaningful. For instance, Jang et al. [6] demonstrated that excitation of acetylcholine neurons in the dorsomedial striatum significantly increased violation rates while simultaneously decreasing task sensitivity. Complementing this, Reuschenbach et al. [10] reported that animals exhibiting fewer violations showed enhanced performance in stimulus-rule learning. Collectively, these findings highlight critical yet unresolved questions regarding the origins of violations and their broader influence on behavior and task engagement.

To fill this gap, we extend the Bernoulli GLM, also known as logistic regression, to a multinomial model with three possible outcomes: left choice, right choice, and violation. Using data from trained rats, we first show that violations are frequent and negatively associated with task performance. We then identify features that predict violations and find that recent violation history, especially when modeled with an exponentially weighted filter, strongly predicts future violations. We also find that violations degrade performance on subsequent trials by reducing stimulus sensitivity, which we capture using interaction terms between stimuli and violation history. Finally, we show that including these features improves predictive accuracy even when evaluating the model on left and right choices only.

Together, these findings demonstrate that violations are structured, history-dependent events that shape ongoing decision-making behavior. Modeling them explicitly yields a more complete view of task engagement. Our work provides a principled extension of current behavioral models and opens the door for future analyses that incorporate multi-class choice behaviors into theories of learning, motivation, and decision making.

## Materials and methods

### Dataset

The behavioral data we analyzed in this study was originally collected as part of experiments described in Akrami et al. [1], where rats performed a Parametric Working Memory task involving auditory discrimination of sound loudness. Briefly, they trained sixteen male Long–Evans rats (*Rattus norvegicus*), aged between 6 and 24 months, on the task, which required them to judge whether the first (*s_A_*) or second stimulus (*s_B_*) (both broadband noise stimuli that varied between 60–92 dB) had greater loudness when presented with a multi-second delay between them. Rats indicated their choice by selecting either the left or right port, with correct responses rewarded with water. The original dataset is publicly available [11].

For the current analyses, we reconstructed the dataset to address inaccuracies identified in the previously published data, particularly concerning violation trials (originally referred to as *mistrials*; S1 Fig). We addressed two specific issues. First, the original dataset stopped recording violation trials after session 200, which was prior to many animals reaching full training proficiency, thereby significantly limiting the data available for modeling trained behavior. Second, there was erroneous labeling of violations for a subset of events. Specifically, if a rat did not initiate a trial within 200 s, the trial was restarted and marked as a violation. Using raw files indexed in our MySQL database, we reprocessed the data and aligned it with the old dataset. This reduced the session violation rate by 8.6 percentage points on average (from 32.1% to 23.5% over sessions). Across all animals and training stages, the dataset comprised 2,711,970 trials over 9,240 sessions. A session was defined as a single calendar day of training, typically lasting 2–3 hours and occurring at approximately the same time of day. Training sessions were typically conducted on consecutive days, resulting in an inter-session interval of approximately 24 hours. Session-level statistics for the trained dataset (trials per session, hit rates, and violation rates) are summarized in Fig 1c–f.

**Fig 1.**
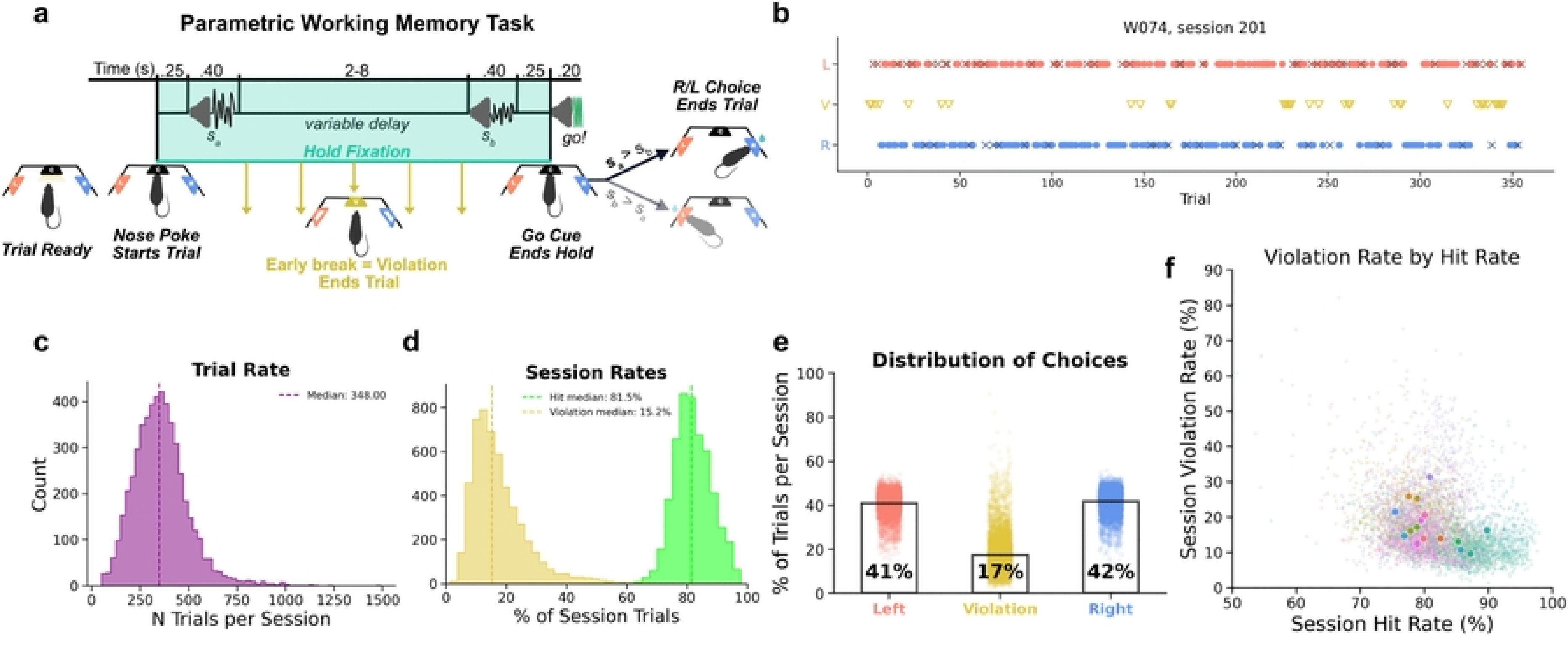
Task and trained dataset overview. (a) Overview of the PWM task from Akrami et al. 2018 with violation event annotation and time stamps. (b) One trained session from animal W074. Each point is one trial; rows indicate left choice (top, red), violation (middle, yellow), or right choice (bottom, blue). Filled circles: correct; x: incorrect; open downward triangles: violations. (c) Distribution of the number of trials per session across all animals in the trained dataset. The dashed line indicates the median (*N* = 16 rats, *n* = 5,210 sessions). (d) Distributions of session hit rate (percentage correct on non-violation trials, green) and session violation rate (yellow), both as a percentage of session trials. The dashed line indicates the median. (e) Choice distribution across trained sessions. Points are individual sessions; bars show mean ± SE. (f) Session violation rate versus session hit rate. Faint points: individual trained sessions; solid points: animal means.

### Animal ethics and welfare

The present study involved a secondary analysis of previously collected behavioral data described in Akrami et al. [1]; no new animal procedures, anesthesia, analgesia, or euthanasia were performed for the present study. The original animal procedures were approved by the Princeton University Institutional Animal Care and Use Committee (IACUC) and were conducted in accordance with National Institutes of Health guidelines.

Animals were water restricted, receiving a minimum daily water allotment equivalent to 3-5% of body mass. Any portion not earned during behavioral training was provided during a supplemental period after training, and animals could earn additional water by completing more trials. Food was available *ad libitum*. Animals were monitored and received appropriate veterinary care and analgesia as needed to minimize pain and distress.

For animals that underwent surgery as part of the original experiments, anesthesia was maintained with isoflurane (1.5-2%), with ketamine and buprenorphine administered during surgery and ketoprofen administered post-operatively. Animals received free access to water for 7 days after surgery and analgesia for 3 days. At the completion of the original experiments, animals were euthanized either under ketamine/xylazine anesthesia followed by transcardial perfusion or by an overdose of pentobarbital solution (Fatal-Plus).

### Training curriculum

There were four training stages used to shape behavior towards the final task that are described in detail in Akrami et al. 2018 [1]. Briefly, Stage 1 “Grow Nose Poke” grew center-port fixation from 10 ms up to 8 seconds with no sounds playing except for the go cue. Next, Stage 2 “Always Reward” introduced auditory stimuli (*s_A_* and *s_B_*) by growing them into the fixation duration. This stage lasted 2 days, during which fixation times increased from 10 ms to 8 s on average, and animals received rewards regardless of initial choice accuracy as long as they eventually poked the correct port. Stage 3 “Delayed Reward” required discrimination of auditory stimuli across two discrete delays (typically 2 and 3 s). Incorrect responses could still retrieve the reward after a penalty delay of 1–5 s, depending on the animal. Finally, Stage 4 “Never Reward” represented the full task, requiring correct discrimination across multiple delays (commonly 2, 3, 4, and 6 s) to receive rewards. A subset of animals (N = 11) then underwent psychometric trials varying the intensity of *s_A_* while holding *s_B_* constant (S2 Fig). The main analyses of trained behavior, including model fitting and evaluation, used only Stage 4 sessions that met the criteria below. In a separate analysis, we used Stage 1 data to test whether violation rates and time spent in fixation training were associated with violation rates after training (S5 Fig).

### Criteria for determining trained behavior

To determine when animals could be considered “trained” and thus exhibiting stable, stationary performance, we applied quantitative criteria based on rolling averages of behavioral metrics (S3 Fig). We used a rolling performance window of 21 sessions and declared animals trained when the rolling average exceeded a 72.5% hit rate (*n_sessions_* = 3, 848 excluded). Additionally, we analyzed violation rates and removed any session where the percentage of violation trials exceeded 50% within a rolling 7-session window (i.e., the session itself plus the three preceding and three following sessions). Four animals met this criterion in their final sessions of training (*n_sessions_* = 141). We also excluded any session containing fewer than 50 trials or a violation rate greater than 99% (*n_sessions_* = 41). We only kept sessions that met these criteria, and this yielded a dataset with 5,210 sessions across 16 animals totaling 1,866,003 trials.

### Session-level behavioral analysis

To characterize the prevalence and temporal structure of violations in trained animals, we conducted a series of behavioral analyses at the session and animal levels.

#### Session hit rate and violation rate

For each trained session we computed hit rate as the fraction of non-violation trials answered correctly and violation rate as the fraction of trials with a violation. We modeled session violation rate as a function of session hit rate using a linear mixed-effects model with a random intercept per animal (REML in statsmodels).

#### Training-history predictors

For each animal we took the mean of session-level violation and hit rates during trained stage 4 sessions. Stage 1 (fixation growth) predictors were the mean session violation rate and the number of unique stage 1 sessions. Sessions to trained was the session index of the last low-to-high crossing of a 72.5% hit rate computed over a 21-session rolling window (S3 Fig). Associations with trained violation rate were assessed with Pearson correlation across all animals (uncorrected for multiple comparisons).

#### Violation rate across session position

Trial index within each session was normalized as position / (*n_trials_* - 1). For progress bins in S6 Fig, all trials were assigned to one of 10 equal fractions; violation rates were pooled over trials within each animal and bin, and per-animal linear slopes across bin centers were tested against zero with a one-sample t-test. For edge-aligned plots, violation and hit rates were computed at trial offsets 1–20 from session start and −20 to −1 from session end, then averaged across animals (SEM).

#### Autocorrelation analysis

We computed autocorrelograms of violation trials within each animal–session for *±*20 trial lags, and then averaged autocorrelations across sessions. Sessions with no violations were eligible for exclusion, but every session contained at least one violation (*n* = 5,210 sessions). To estimate uncertainty in the observed mean autocorrelation, we computed 95% percentile-bootstrap confidence intervals by resampling sessions with replacement 1,000 times. We generated an empirical null distribution by randomly permuting violation labels within each session and recomputing the mean autocorrelogram across sessions for 10,000 permutations. The null envelope was defined as the 2.5th-97.5th percentile range of the resulting permutation distribution at each lag. Statistical significance was assessed for the 20 unique nonzero lags (lags 1-20) using two-tailed empirical *p*-values, calculated as the proportion of permuted mean autocorrelations with absolute magnitude at least as large as the observed mean, with the standard +1 finite-permutation correction. *P* -values were corrected for 20 comparisons using the Bonferroni method. To test whether session-edge artifacts influenced these results, we repeated the analysis after dropping the first and last 10 trials of each session.

### Models

#### Binary logistic regression

To model an animal’s left or right choices, we first implemented a binary logistic regression model after dropping violation trials. For each trial *t*, the model quantified the probability of the animal making a right choice (*y_t_* = 1) using a standard logistic (sigmoid) function:

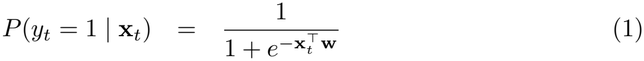

where **x***_t_* represents the vector of task-related regressors for trial *t* (such as the stimuli *s_A_* and *s_B_*) and **w** is a vector of weights with elements *w_j_*. We incorporated a bias term (intercept) by adding a constant (“1”) element to the vector of regressors. We fit the model weights by maximizing log-likelihood subject to an L2 regularization penalty to prevent overfitting. We carried this out by minimizing the penalized negative-log-likelihood, given by:

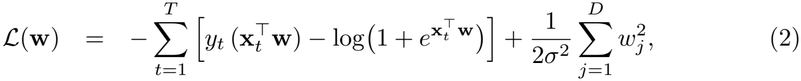

where *y_t_* denotes the observed binary choice (coded as 0 for left and 1 for right) for trial *t*, *T* is the number of trials, *D* is the number of weights (excluding the bias term), and *σ*^2^ represents a prior variance hyperparameter for regularizing the weights, which we tuned separately for each animal on its held-out test set. We minimized this loss for model parameters **w** using the Broyden–Fletcher–Goldfarb–Shanno (BFGS) algorithm implemented in the scipy.optimize.minimize function in Python (3.10).

#### Multinomial logistic regression

To extend our analysis from binary left and right choices to include violation trials, we implemented a multinomial logistic regression model with three classes or outcomes. This approach generalizes the binary logistic regression model by employing a multinomial (softmax) logistic function, thereby enabling simultaneous prediction of the three discrete behavioral outcomes. Under this model, the probability of choice *c* is given by:

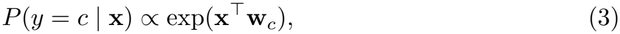

where **w***_c_* represents the weights for each outcome class *c*. To obtain normalized probabilities, these values are divided by their sum, 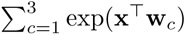. The penalized negative-log-likelihood function for this model is given by:

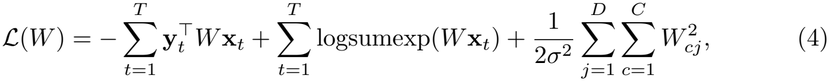

where **y***_t_* represents the observed outcome for trial *t* encoded as a one-hot vector, *W* = [**w**_1_ **w**_2_ **w**_3_]^T^ is a *C ×* (*D* + 1) matrix formed by placing the per-class weight vectors **w**_1_, **w**_2_, and **w**_3_ along its rows, and 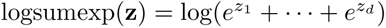 is the “log-sum-exp” function for any vector **z**. As before, *T* is the total number of trials, *D* is the number of regressors (excluding the bias term), and *σ*^2^ represents the hyperparameter governing L2 regularization. Consistent with the binary model, we did not regularize the bias weight, and optimization was performed with the BFGS algorithm in Python’s SciPy.

### Feature design & choice labels

For each trial *t*, the regressor vector **x***_t_* contained the stimulus and choice-history variables used to model behavior, along with a constant bias term. To model animal choices, we used similar features to Akrami *et al.* 2018 [1] and Roy *et al.* 2021 [2]. We refer to this feature set as the “baseline” model. The features for this model are: *s_A_*, the standardized stimulus A loudness, *s_B_*, the standardized stimulus B loudness, the animal’s previous choice, the previous correct choice, and the average loudness of stimulus A and B on the previous trial. For detailed information on the encoding of the features see S1 Table.

We created two new feature types for analyzing violations. First, a previous violation history term. This term could be either a binary variable indicating if the previous trial was a violation, or the exponentially filtered history of previous violations. To create the exponentially filtered violations regressor, we convolved the Boolean time series of previous violations (violation=1, no violation=0) with a decaying exponential kernel with time constant *τ*, where *τ* was tuned separately for each animal (S4 Fig). The convolution was performed independently within each session, and the resulting values were scaled by the maximum across all sessions for an animal to normalize the output between 0 and 1.

Next, we were interested in capturing the effect of previous violation history on stimulus encoding to see if violation trials increased or decreased the animal’s sensitivity to the auditory stimulus. To do this, we created a stimulus-violation history interaction term. This involved taking the multiplicative combination of a stimulus feature (e.g., *s_A_*) and a violation history feature (e.g. binary previous violation). For each feature set, an interaction term was always made for each stimulus feature and either binary or filtered violation history.

Finally, choice labels (*y*) were encoded as Left = 0 and Right = 1 for the binary model and one-hot encoded as Left = [1 0 0], Right = [0 1 0] and Violation = [0 0 1] for the multinomial model.

### Model fitting

Here, the design matrix *X ∈* ℝ*^T^*^×(*D*+1)^ was formed by stacking the trial-wise regressor vectors 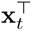 across all *T* trials, so that each row corresponds to one trial and each column corresponds to one feature, including the bias term. For each animal, we then split sessions into training and test sets using an 80/20 partition. A standard experiment then swept over values of the prior standard deviation *σ* (which sets the L2 penalty) in the set

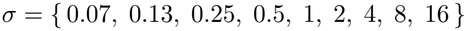

and selected the value with the lowest test negative log-likelihood. To determine the best time constant *τ* value to use for a filtered history regressor, a grid search over *τ* and *σ* hyperparameters was performed for each animal with *τ* values in the set:

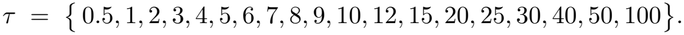

### Model comparison

For each animal, we used a single 80/20 split of sessions into training and test sets, with model parameters fit on the training set and hyperparameters selected based on performance on the held-out test set. Specifically, we tuned the L2 regularization parameter *σ* for all models and, for models that included filtered violation history, we jointly tuned *σ* and the filter time constant *τ*. For each fit, we evaluated predictive performance on the held-out test set by computing the log-likelihood of the observed choices under the fitted model, (*LL*_model_). This quantity was defined as the negative of the data-fit term in the corresponding penalized negative-log-likelihood objective (Eqs. 2 and 4), excluding the L2 regularization penalty. We additionally computed the log-likelihood of a null model (*LL*_null_), which was the mean log-likelihood of the test choices under the empirical distribution of choice frequencies across the test set. The null model provides a baseline that reflects the predictive performance of a model with no sensitivity to features or history, serving as a lower bound for model comparison.

To compare models on a normalized scale, we computed bits per trial for each animal and model. Bits per trial quantify the improvement in predictive accuracy over the null model in units of information. Specifically, for each model, we computed the difference in log-likelihood between the model and the null model on the test set, normalized by the number of test trials:

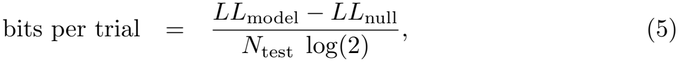

where *LL*_model_ and *LL*_null_ are the test log-likelihoods of the fitted and null models respectively, and *N*_test_ is the number of test trials.

Next, to directly compare predictive performance on left/right decisions between binary and multinomial models, we evaluated multinomial models using a restricted softmax likelihood that excluded the violation class from the denominator. Specifically, we computed the negative log-likelihood on the test set using only the logits associated with left and right choices:

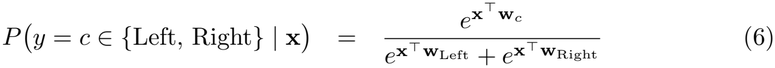

This allowed us to assess whether training a multinomial model with violation regressors improves prediction of left/right choices, while holding evaluation metrics consistent with the binary framework.

### Psychometric analysis

To assess how violation history modulates stimulus-based decision-making, we simulated psychometric curves using the fitted weights from the multinomial logistic regression model. Specifically, we used the fitted stimulus weights, stimulus-by-previous-violation interaction weights, and bias term to compute the decision variable (*z*).

Previous-violation status (*v_x_*) determined whether the interaction weights contributed to the decision variable:

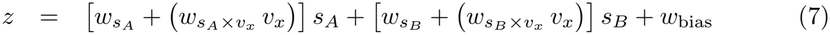

where 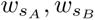 are the main effect weights for stimuli, 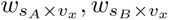 are the weights for the interaction between violation history and stimulus, and *w*_bias_ is the bias term. These relative weights were computed from the fitted multinomial model by subtracting the left-choice weight from the right-choice weight for each feature (e.g., 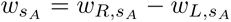). We computed the probability of a rightward choice using the sigmoid function:

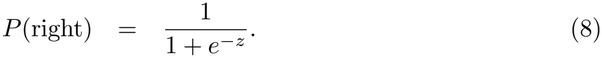

Simulations were performed over a grid of *δ* = *s_A_ − s_B_* values spanning from –2 to 2 to approximate the standardized stimulus on post-violation (*v_x_*= 1) and post non-violation (*v_x_* = 0) trials. To quantify the effect of violation history on stimulus sensitivity, we computed the slope and lapse rates from simulated psychometric curves generated using fitted model weights.

The psychometric slope was calculated as the derivative of the simulated probability of a rightward choice with respect to stimulus difference (*δ*) at *δ* = 0. This measure quantifies stimulus sensitivity near the decision boundary: a steeper slope indicates that choices are more strongly influenced by stimulus evidence, whereas a shallower slope indicates reduced stimulus sensitivity.

Upper and lower lapse rates were defined as the model-predicted error probabilities at the two stimulus extremes: *p*_right_ at *δ* = *−*2 and 1 *− p*_right_ at *δ* = 2. These values were summed to obtain a combined lapse rate. This measure quantifies the animal’s performance on trials with the easiest stimulus conditions: a larger lapse rate indicates reduced attention or engagement. Each metric was compared across conditions using a paired t-test when normality was confirmed by the Shapiro–Wilk test, or otherwise using a Wilcoxon signed-rank test.

### Variability in model improvement across animals

For each animal, the model improvement analyzed was the difference in bits per trial between the filtered violation history and interaction multinomial model and the baseline binary model. The post-violation drop was the difference in percent correct after non-violation versus violation trials, computed per session and averaged across sessions. Across-animal associations were assessed with Pearson correlations and least-squares fits. Repeat-violation probability was the probability of violating on the trial after a violation; partial correlations controlling for it were computed from the residuals of linear fits on this covariate. For the within-animal comparison, we split each animal’s trained sessions at its median session violation rate, computed the post-violation drop in each half, and compared halves with a paired t-test.

### Data & code availability

The reconstructed trial-level dataset (all training stages and the trained modeling subset), with a codebook, will be available on Zenodo upon publication (DOI). The previously published data used for comparison in S1 Fig are available at https://doi.org/10.6084/m9.figshare.12213671.v1. Analysis is available at https://github.com/Brody-Lab/Breda-Violations-GLM-PLOSOne.

## Results

### Parametric Working Memory task and violations

Our analyses focus on data collected by Akrami et al. (2018) [1, 11] on rats performing the PWM task. The structure of the task is illustrated in Fig 1a with exemplar trial sequence in Fig 1b. A light in the center port indicated that a new trial was available, prompting the rat to initiate a nose-poke and maintain fixation in the center port. After a 0.25 second settling-in period, stimulus A (*s_A_*) was presented for 0.4 seconds, followed by a variable discrete delay between 2 to 8 seconds. Then, stimulus B (*s_B_*) was presented for 0.4 seconds, followed by an additional 0.25 second delay. Finally, a 0.2 second go cue signaled that the rat could withdraw from the center port and report its choice. The task required rats to compare the loudness of *s_A_* and *s_B_* and report which stimulus was louder by selecting one of two lateral choice ports (e.g., right if *s_A_* was louder). Thus, the rat was required to maintain fixation from initiation of the center nose-poke until go-cue onset, for a total duration of 1.3 + delay seconds. Withdrawal before the go cue aborted the trial and constituted a violation. We sought to study the effects of violations, which are typically excluded from behavioral and neural analyses, leaving their impact unknown.

To do this, we first recreated the dataset to address inaccuracies in how these trials were originally tracked (See *Methods*, S1 Fig). We further filtered this dataset to include only sessions after animals were considered trained on the task (See *Methods*, S3 Fig; 1,866,003 trials, 5,210 sessions, N = 16 rats). Achieving this training criterion required substantial time, averaging 242 *±* 116 sessions (8.0 *±* 3.8 months). Once trained, animals completed 326 *±* 130 sessions (range 114–552).

Animals performed 358 *±* 140 trials per session on average ( (Fig 1c) with an average session performance of 81.9 *±* 6.2% correct on non-violation trials (Fig 1d). Notably, violations accounted for an average of 17.4 *±* 9.2% of session trials (Fig 1d,e). To relate violations to task performance, we fit a linear mixed-effects model across sessions with random intercepts for each animal, which revealed a significant negative relationship between session violation rate and hit rate (*β* = *−*0.342 *±* 0.020; *z* = *−*17.3; *p <* 0.0001; Fig 1f). Animals with higher violation rates during fixation training (stage 1, Grow Nose Poke) tended to have higher trained violation rates, although this association did not reach significance (*r* = 0.48*, p* = 0.06; S5 Fig a). The trained violation rate was unrelated to the number of sessions spent in fixation training (*r* = *−*0.13*, p* = 0.63; S5 Fig b) or to the number of sessions required to reach the trained criterion (*r* = 0.20*, p* = 0.46; S5 Fig c).

Together, these results indicate that while violations are prevalent and negatively impact overall performance, session- and animal-level metrics fail to explain their variability. We therefore turned to a generalized linear model (GLM) to test whether trial-by-trial task variables and behavioral history could predict violation occurrences.

### Violation history predicts future violations

To model trial outcomes, we extended a binary logistic regression framework used in prior work [1, 2] (Fig 2a) into a multinomial logistic regression, allowing us to predict left, right, or violation choices (Fig 2b). This approach estimates a separate weight for each feature-class combination, which was essential for identifying predictors of violations.

**Fig 2.**
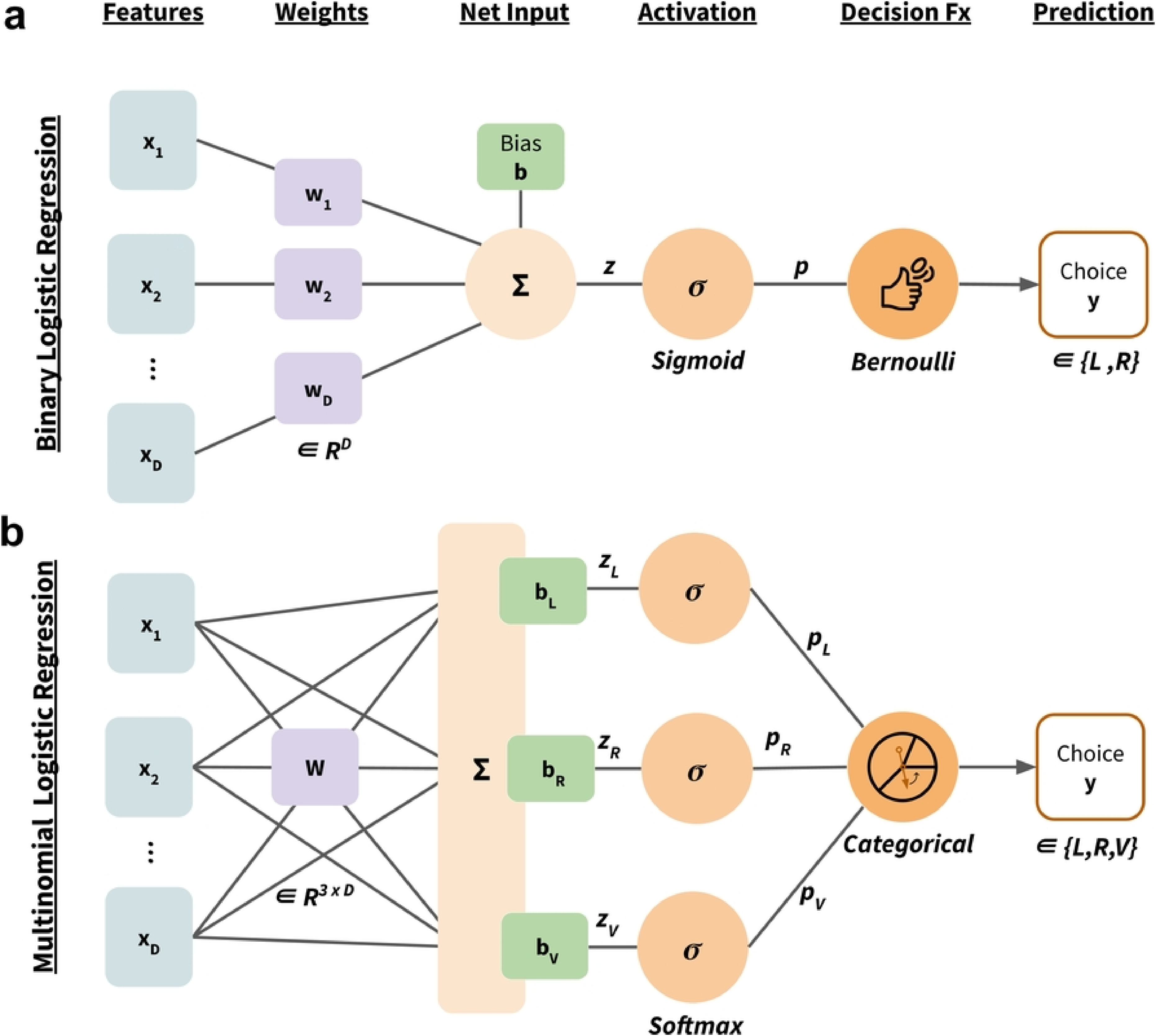
Binary and multinomial logistic regression models. (a): Diagrammatic overview of binary logistic regression model. A feature vector **x** *∈* ℝ*^D^* is linearly combined with a weight vector **w** *∈* ℝ*^D^* and bias term *b* to produce a scalar logit *z* = **w***^⊤^***x** + *b*. This is passed through a sigmoid activation function *σ*(*z*), to produce a probability *p ∈* (0, 1), which is sampled from Bernoulli(*p*) to yield a binary choice *y ∈ {L, R}*. (b): Multinomial logistic regression with 3 classes: Left, Right and Violation. The same input vector **x** *∈* ℝ*^D^* is mapped via a weight matrix *W ∈* ℝ^3×*D*^ and class-specific bias terms to produce a vector of logits **z** = *W* **x** + **b**. These logits are passed through the softmax function *σ*(**z**) to yield a probability distribution **p** = (*p_L_, p_R_, p_V_*). The predicted label is then sampled from Categorical(*p_L_, p_R_, p_V_*) to yield a choice *y ∈ {L, R, V}*.

Preliminary inspection of behavior suggested that violations often occurred in groups. To quantify this, we computed the autocorrelation of violations within each session and compared it to a null distribution generated by shuffling violation labels within sessions (see *Methods*). Violations were positively autocorrelated. This was strongest at short lags (lag-1 autocorrelation = 0.117), and 18 of the 20 tested lags remained significant after Bonferroni correction (Fig 3a), confirming that violations are temporally clustered.

**Fig 3.**
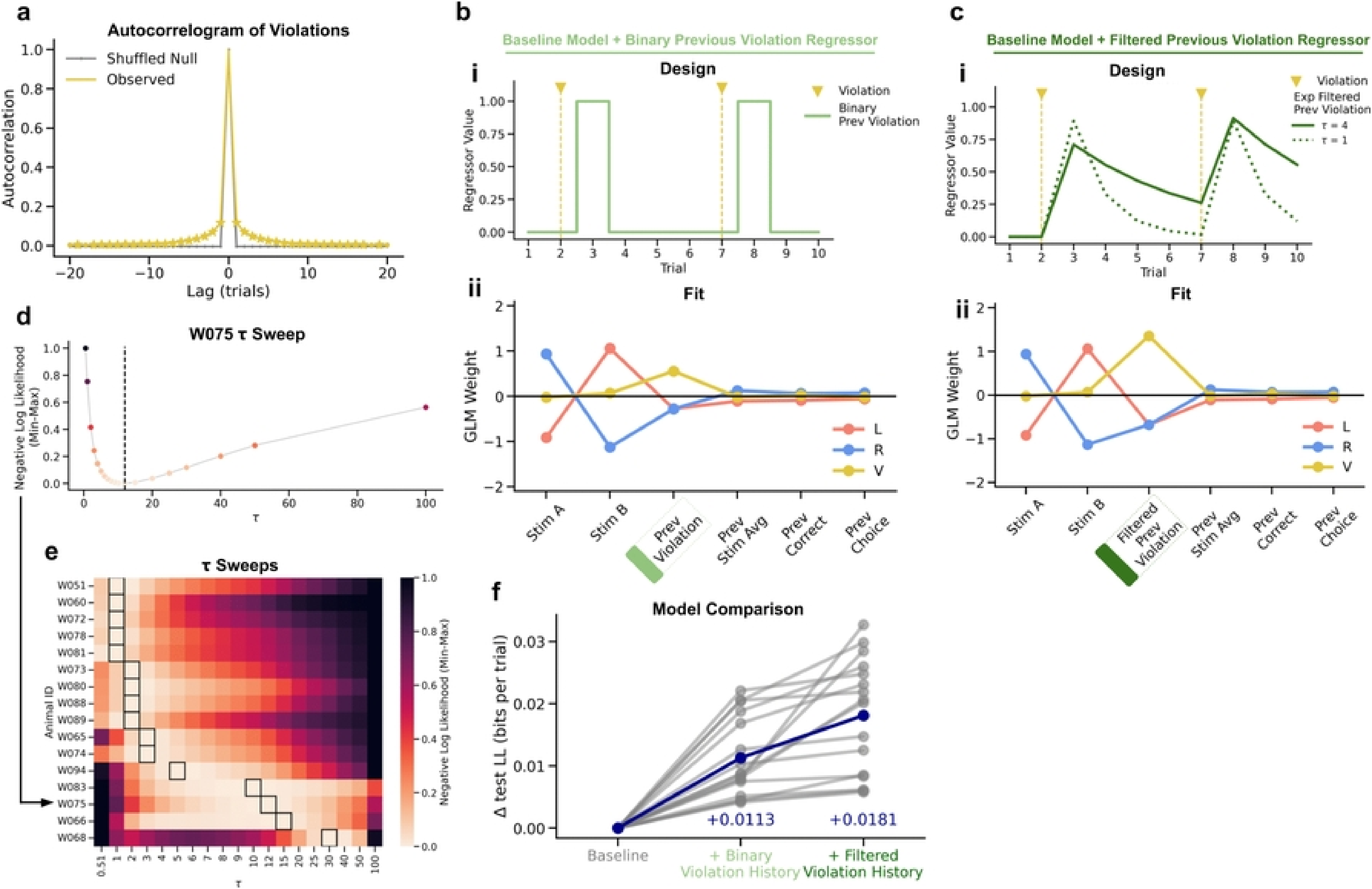
Violation history predicts future violations. (a) Mean within-session autocorrelogram of violations (yellow) with 95% bootstrap confidence intervals, compared with a null distribution from 10,000 within-session permutations of violation labels (gray; mean and 2.5th-97.5th percentile envelope), over a *±*20-trial lag. Markers indicate significance from two-tailed empirical permutation *p*-values with Bonferroni correction over lags 1-20 (★ = *p <* 0.05, *•* = *p ≥* 0.05). (b-i) Schematic of the binary violation history regressor (light green), indicating whether the immediately preceding trial was a violation (yellow). (b-ii) Logistic regression weights from the multinomial model including the binary history regressor (light green). Lines represent weights for each choice output, averaged across all animals. (c-i) Schematic of the exponentially filtered violation history regressor (dark green) for two values of the time constant *τ*. The solid line indicates *τ* = 4, and the dashed line indicates *τ* = 1. We used an exponential filter length of 5*τ* trials to ensure full decay. (c-ii) As in (b-ii), but using the exponentially filtered violation history regressor (dark green). (d) Example sweep of *τ* values for one animal, showing test negative log-likelihood (nll) as a function of *τ*. The black dashed line marks the minimum nll and the selected *τ* value for that animal. For visual comparison across animals, nll was scaled between 0 and 1. (e) Heatmap of scaled test nll as a function of *τ* for each animal. The black box indicates the minimum nll and selected *τ* for the model in (c). (f) Change in model performance (test set log-likelihood, in bits per trial) relative to the baseline multinomial model. For every animal considered (gray lines, *N* = 16), the exponentially filtered violations model outperformed the previous-violation model. The dark blue line and text indicate the mean.

Clustering could also arise if violations were concentrated at particular points in a session, so we next examined violation rates across the session (S6 Fig a). Dividing each session into ten equal bins of trials revealed no consistent linear trend (+0.10 percentage points per bin; one-sample *t*-test on per-animal slopes, *t* = 1.19, *p* = 0.25), although rates were highest in the first bin (*∼*24%). Aligning trials to session boundaries revealed sharper structure: the first trial was a violation in 95% of sessions, falling to *∼*20% by trial 10, and rates rose over the final *∼*5 trials to 54% on the last trial (S6 Fig b,c). These boundary effects likely reflect residual water in the ports from rig testing before the session and room activity at session end, when animals trained in parallel are returned to their cages.

To test whether these boundary effects drove the clustering, we repeated the autocorrelation analysis after excluding the first and last 10 trials of each session (S6 Fig d). Autocorrelation was reduced but remained significant at lags 1-7 (lag-1 autocorrelation = 0.078), and a violation still increased the probability of a violation on the following trial (9.9% vs. 12.1% for full sessions; 16 of 16 animals; one-sample *t*-test, *t* = 11.1, *p <* 10*^−^*^7^). Thus, session boundaries do not account for the short-range clustering of violations. We therefore retained all trials in subsequent analyses.

To capture this short-range clustering in our model, we introduced a binary violation history regressor: a single-trial lag indicating whether the previous trial was a violation (Fig 3b-i). This feature had a large positive weight for the violation class, suggesting that rats were more likely to violate if they had just done so on the preceding trial (Fig 3b-ii).

We then extended this feature to capture longer-range effects by constructing an exponentially filtered violation history regressor (Fig 3c-i). This feature was created by convolving a binary history of previous violations with a decaying exponential kernel (see *Methods*, S4 Fig), allowing us to model the influence of multiple past trials. The decay time constant (*τ*) was optimized separately for each animal and ranged from 1 to 30 trials, with a median of 2 (Fig 3d,e). This regressor also carried a large positive weight for the violation class (Fig 3c-ii), reinforcing the notion that recent violation history strongly predicts future violations.

Finally, we compared three model variants. The first was a baseline model that used a feature set previously designed for binary models of the task [1, 2] (S1 Table). We compared this to a baseline model with binary violation history added, and one with filtered violation history added. Adding binary or filtered violation history improved model performance by 0.0113 and 0.0181 bits per trial, respectively (Fig 3f). Test sets averaged 23,538 trials, so these gains correspond to an average animal’s test data being about 10^80^ and 10^128^ times more likely under the respective models. Together, these findings demonstrate that violation history, especially when distributed over several trials, strongly influences the likelihood of a violation on the current trial.

### Violations negatively interact with stimuli and decrease performance

Having identified the variables that predict violations, we next examined how violations relate to overall task performance. Specifically, we asked whether violations reflect isolated motor errors or if they also impair stimulus-driven performance on subsequent trials. We observed that performance, measured by percent correct, significantly decreased following a violation trial (Not Previous Violation: mean ± SD 81.3 ± 4.1% vs. Previous Violation: 77.8 ± 3.5%, N = 16, *n*_sessions_ = 5,210; Paired t-test, *t* = *−*6.121, *p* = 1.96 *×* 10*^−^*^5^; Fig 4a).

**Fig 4.**
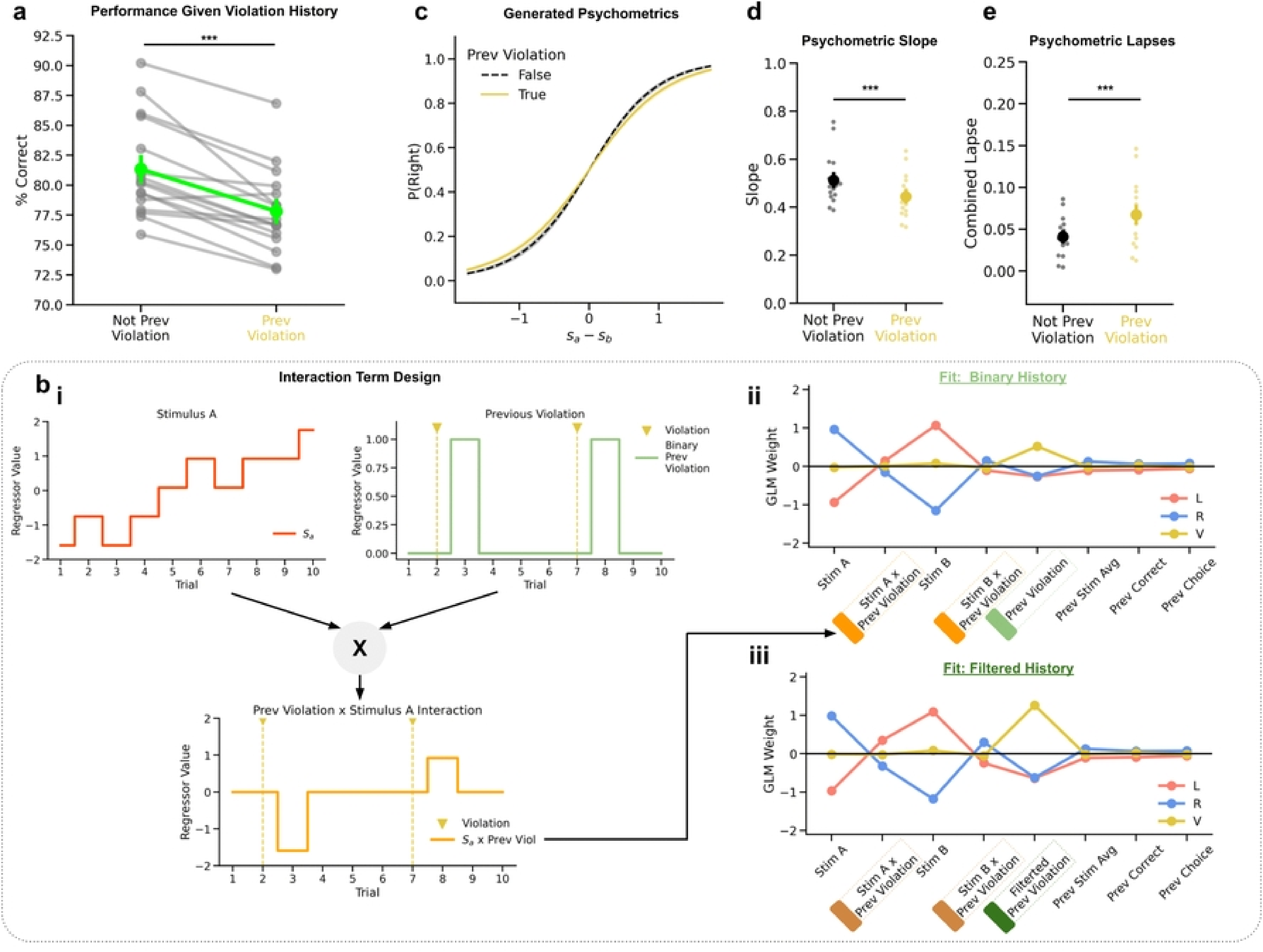
Violation history impairs stimulus-driven performance. (a) Performance measured as percent correct following non-violation versus violation trials. Gray lines indicate individual animals (N = 16). Lime green line indicates the mean. Error bars indicate standard error of the mean. *** indicates *p <* 0.001. (b-i) Example schematic of the stimulus–violation-history interaction regressor (orange) for Stimulus A, formed by multiplying the standardized Stimulus A regressor (red) with the previous-violation history regressor (light green). (b-ii) Logistic regression weights from the multinomial model including the binary interaction regressor (light orange). (b-iii) Logistic regression weights from the multinomial model including the filtered history term (dark green) and stimulus–history interaction terms (dark orange). (c) Simulated probability of a rightward choice across standardized stimulus differences (*δ* = *s_A_ − s_B_*) following a violation (yellow) or non-violation (gray) trial, generated using each animal’s fitted stimulus and interaction weights. (d) Psychometric slope at *δ* = 0 for each condition in (c). (e) Combined lapse rate (upper + lower) for each condition in (c), calculated as the sum of the model-predicted error probabilities at the two stimulus extremes (*δ* = *−*2 and *δ* = 2).

To test whether our model could account for this effect, we introduced a stimulus–violation history interaction regressor. We constructed this by multiplying each stimulus regressor by a violation history regressor (binary or filtered; Fig 4b-i). The resulting models revealed interaction weights that were opposed in sign to the corresponding stimulus weights, suggesting that violations suppressed stimulus sensitivity and thus impaired performance (Fig 4b-ii,b-iii).

To assess whether this mechanism could reproduce the behavioral effect, we used each animal’s fit weights to simulate psychometric curves for trials following a violation versus those that did not (see *Methods*). We summarized these curves using two behaviorally interpretable measures: psychometric slope, which reflects sensitivity to stimulus evidence near the decision boundary, and combined lapse rate, which reflects errors at the two easiest stimulus conditions. A steeper slope indicates that choices are more strongly guided by stimulus differences, whereas a shallower slope indicates reduced stimulus sensitivity. A higher lapse rate indicates more frequent errors when the stimulus provides strong evidence, potentially reflecting inattention or disengagement.

The simulated post-violation curves showed a significant decrease in slope (Not Previous Violation: mean ± SD 0.513 ± 0.105 vs. Previous Violation: 0.444 ± 0.091; Wilcoxon signed-rank test, *W* = 6.0, *p* = 4.27 *×* 10*^−^*^4^) and a significant increase in lapse rate (Not Previous Violation: mean ± SD 0.041 ± 0.023 vs. Previous Violation: 0.067 ± 0.039; Paired t-test, *t* = 4.68, *p* = 2.94 *×* 10*^−^*^4^), mirroring the performance drop seen in the empirical data (Fig 4c–e).

Finally, when we compared models with and without interaction terms to the violation-history models presented in Fig 3, we found that a model with filtered violation history *and* stimulus–violation history interaction terms fit best (Fig 5a-b). Compared to the baseline multinomial model, this model produced a 0.019 bit-per-trial increase in log-likelihood, which equates to the data being, on average, 10^137^ times more likely under this model for each animal. These results show that including violation-history interactions improves model fit by capturing additional variability in behavior, specifically by offsetting stimulus-driven choice tendencies on post-violation trials.

**Fig 5.**
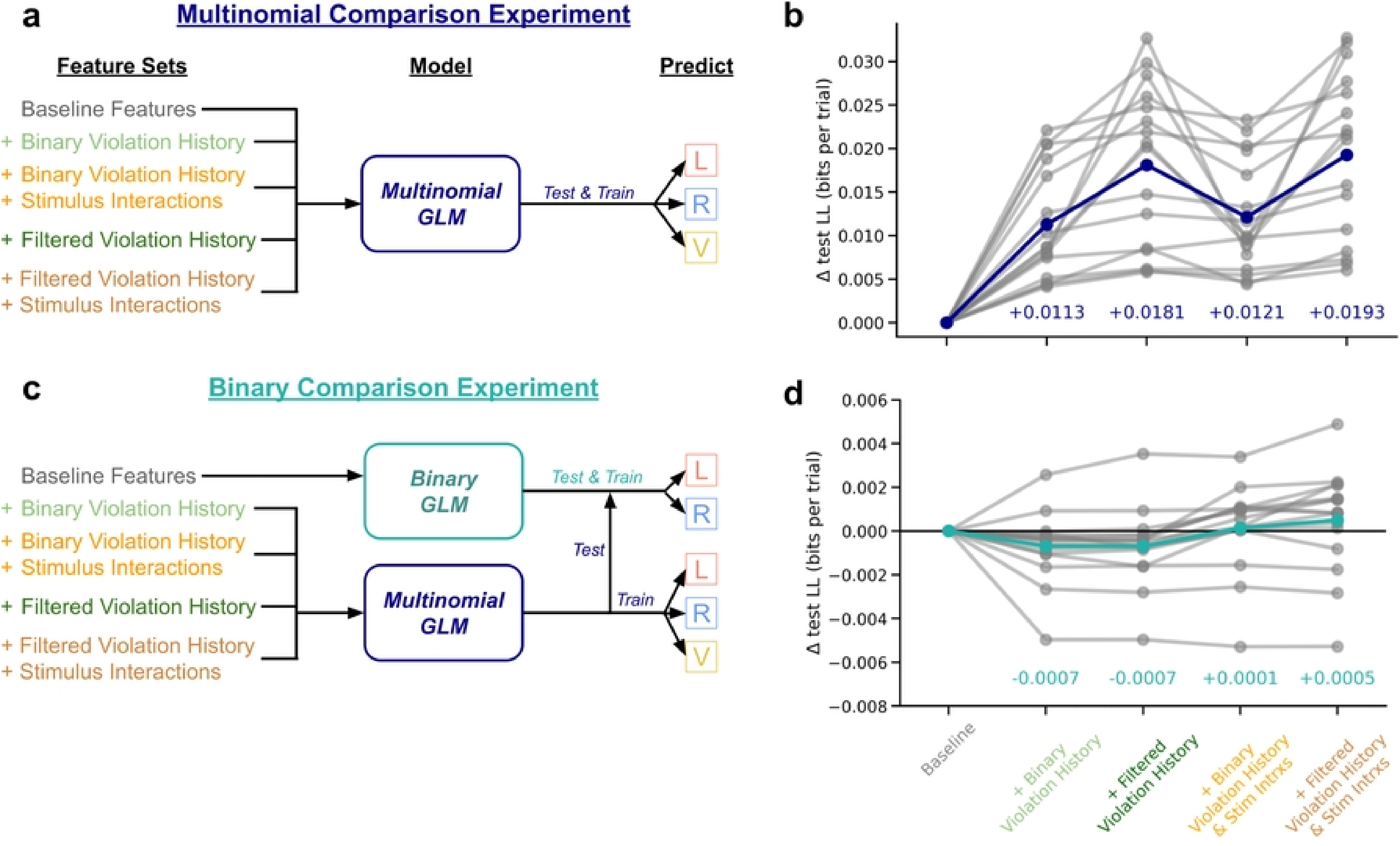
Comparison of model performance across feature sets and evaluation paradigms. (a) Schematic of the Multinomial Comparison Experiment. Multinomial models (dark blue) are trained and tested on left, right, and violation trials using one of five feature sets: a baseline set (gray), violation history regressors (binary: light green; filtered: dark green), and their interactions with stimulus regressors (orange and dark orange). (b) Improvement in test log-likelihood (ΔLL, bits per trial) relative to the baseline features multinomial model, for each feature set in (a). Gray lines indicate individual animals (N = 16); dark blue line and text indicate the mean. (c) Schematic of the Binary Comparison Experiment. Binary models (teal) are trained and tested on left/right trials. Corresponding multinomial models are trained on left/right/violation trials but tested only on left/right trials using a reduced softmax. (d) Improvement in test log-likelihood (ΔLL) relative to the baseline binary model, for each feature set in (a), (c). Gray lines show individual animals; teal line and text indicate the mean. The null model is binary.

### Stimulus–violation interaction features improve multinomial model over binary

Our final analysis asked whether explicitly modeling the violation class confers an advantage when evaluating only on left and right choices. In other words, is there any benefit over the simpler, binary model by using a multinomial model? For each rat we fit a binary logistic-regression model to left and right trials using the baseline feature set and compared it to the four multinomial variants previously described (Fig 5c). The multinomial models were trained on left, right, and violation trials and tested on the same left and right trials as the binary model using a modified two-class softmax function to allow for direct comparison of the log-likelihoods (see *Methods*).

We found that when only violation history terms were included, the multinomial model performed worse than the binary model (binary violation history: –0.0007 bits/trial; filtered violation history: –0.0007 bits/trial; Fig 5d). However, when stimulus–violation history interaction terms were included, the multinomial models performed better than the binary model. The filtered violation history with interaction terms performed best with an average improvement of 0.0005 bits per trial. This corresponds to the data being 10^3^ times more likely under this model. Thus, a multinomial model exceeds a binary model only when it can capture the interaction between stimuli and violation history, underscoring the disruptive impact of recent violations on subsequent decision making.

This improvement, however, was not uniform: the multinomial model outperformed the binary model in 12 of 16 animals (range: *−*0.0053 to +0.0049 bits per trial; Fig 6a). Because the interaction terms capture reduced stimulus sensitivity after violations, we reasoned that animals more disrupted by violations should benefit more. Indeed, model improvement was strongly correlated with each animal’s post-violation drop in accuracy (Fig 4a; Pearson *r* = 0.86, *p* = 2.3 *×* 10*^−^*^5^; Fig 6b), and the four animals with the smallest performance drops (*<* 1.5 percentage points) were the four for which the multinomial model underperformed the binary model. Moreover, animals that violated more showed smaller post-violation drops (*r* = *−*0.74, *p* = 0.0012; Fig 6c) and, correspondingly, smaller model improvements (*r* = *−*0.76, *p* = 7.2 *×* 10*^−^*^4^). Improvement was not related to hit rate (*r* = 0.35, *p* = 0.18).

**Fig 6.**
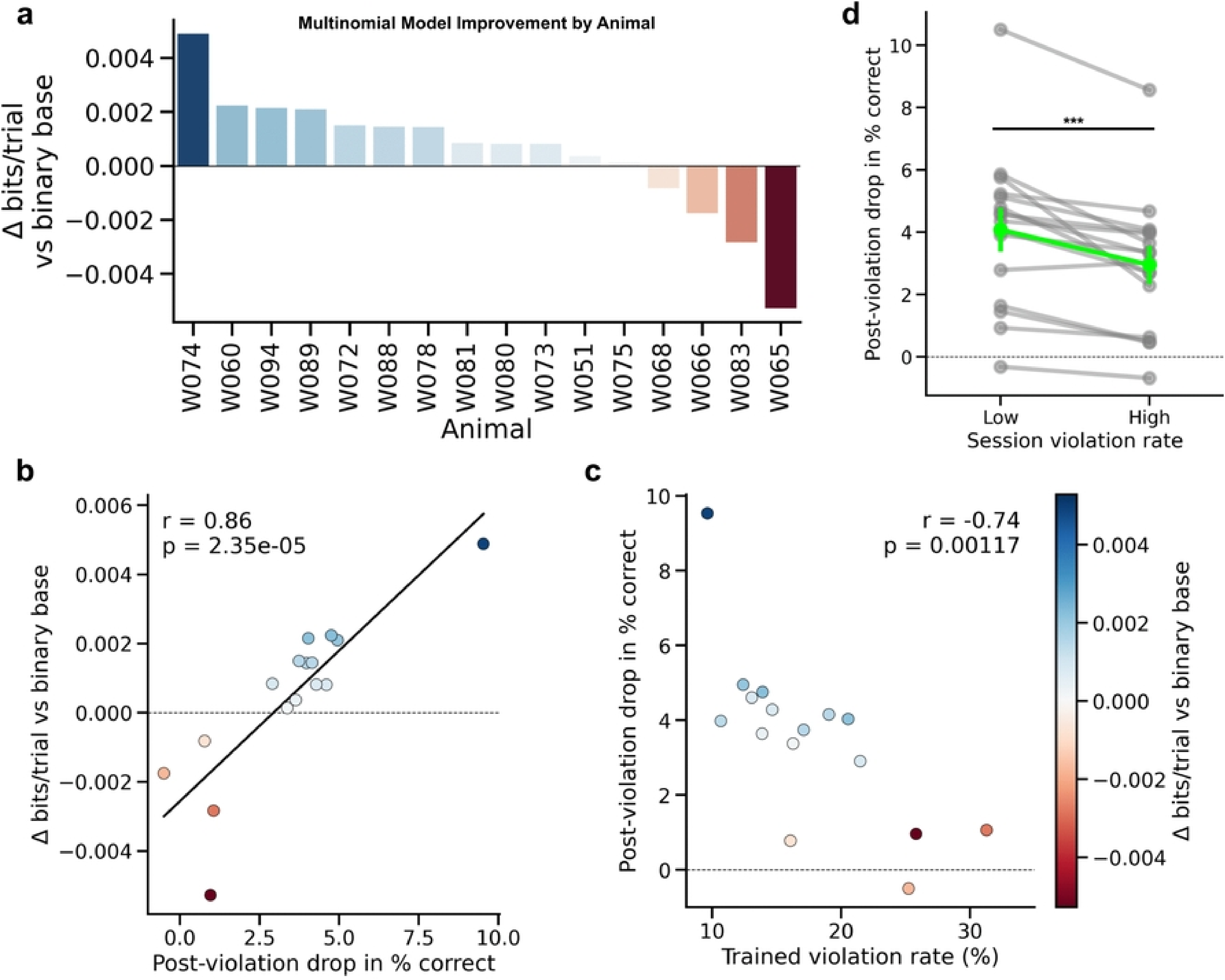
Variability in the multinomial model’s advantage over the binary model. (a) Improvement in test log-likelihood (ΔLL, bits per trial) of the filtered violation history and interaction multinomial model relative to the baseline binary model, for each animal. (b) Improvement versus post-violation drop in percent correct (as in Fig 4a). (c) Trained violation rate versus post-violation drop. In (a)–(c), color indicates improvement (blue: better than binary; red: worse); in (b)–(c), each point is an animal, and lines and statistics are least-squares fits and Pearson correlations. (d) Post-violation drop in each animal’s lower- and higher-violation sessions (median split within animal). Gray lines indicate individual animals (N = 16); lime green indicates the mean *±* SEM. *** indicates *p <* 0.001.

Because violation trials are excluded from the accuracy calculation, high-violation animals could show a smaller drop simply because their disengaged post-violation trials resulted in another violation rather than an error. To control for this, we computed each animal’s probability of violating again on the trial after a violation. The post-violation performance drop was not significantly related to this repeat-violation probability (*r* = *−*0.36, *p* = 0.16), and violation rate still predicted the drop after controlling for it (partial *r* = *−*0.84, *p* = 9.2 *×* 10*^−^*^5^), although violation rate and repeat-violation probability were themselves correlated (*r* = 0.83).

This across-animal pattern suggested that violations may be more disruptive when they are rare. To test this within animals, we split each animal’s sessions at its median violation rate (mean low 13.2% vs. mean high 21.6%). The post-violation performance drop was larger in low-violation sessions in 15 of 16 animals (mean *±* SD 4.1 *±* 2.5 vs. 2.9 *±* 2.2 percentage points; Paired t-test, *t*(15) = 4.84, *p* = 2.2 *×* 10*^−^*^4^; Fig 6d).

Together, these results show that the advantage of the multinomial model is concentrated in animals whose decisions are most disrupted by a preceding violation. This disruption was greater when violations were rare, both across animals and across sessions within an animal, suggesting that a violation has a larger influence on the next decision when it is an unusual event.

## Discussion

In this study, we extended a behavioral modeling approach to explicitly incorporate and analyze violation trials in a Parametric Working Memory (PWM) task [1] (Fig 1). Violations are instances in which rats prematurely break center-port fixation during a trial prior to the response cue. Traditional models of decision-making discard these trials and focus on binary left and right choices. However, violations constitute a substantial fraction of trials and recent work has suggested these events may influence task performance [6, 10]. Therefore, we developed a multinomial logistic regression framework that models left, right, and violation choices to assess the importance and influence of these trials (Fig 2).

Our results show that violations are not random lapses but structured, history-dependent events that significantly shape ongoing behavior. We found that recent violation history, particularly when modeled with an exponentially weighted filter, predicts future violations (Fig 3). Furthermore, violations negatively interact with stimulus weights and reduce stimulus sensitivity, thereby impairing performance on subsequent trials (Fig 4). Incorporating interaction terms between violation history and stimulus features improved model fit and captured behavioral effects observed in the data (Fig 5). Critically, this extended model provided predictive advantages on average even when evaluating only left and right choices, underscoring the broader value of modeling violations explicitly in theories of decision-making.

This advantage, however, varied across animals and was concentrated in those whose decisions were most disrupted by a preceding violation (Fig 6). Interestingly, this disruption was larger when violations were rare, both across animals and across sessions within an animal. It is possible that a rare violation is a salient event that draws attention away from the next trial, analogous to the orienting account of post-error slowing, in which slowing is greatest when errors are infrequent [12].

Several limitations of the present study suggest directions for future work. First, because violations were coupled to reward omission and timeout, we cannot distinguish cognitive disengagement from the effects of punishment and disrupted trial cadence. Future experimental manipulations of accumulated penalties could distinguish these mechanisms and clarify how punishment shapes subsequent performance.

Our analysis also treats all violations as a single category, without distinguishing early violations (before stimulus B) from late violations (after stimulus B onset). This distinction may be meaningful, as early violations could reflect disengagement or low arousal, whereas late violations, occurring after the animal has received the information needed to make a decision, may reflect impulsivity near the decision point. Future work could examine how these subtypes vary across animals and sessions and model them as distinct behavioral outcomes (left, right, early violation, and late violation).

A further limitation concerns the structure of the multinomial model itself. In a softmax over left, right, and violation outcomes, the left/right weights also determine the probability of a violation, so the model necessarily predicts fewer violations when the evidence for either choice is strong. When an animal’s violations do not depend on evidence strength, as is likely for violations that occur before stimulus B, the joint fit compensates by shrinking the left/right stimulus weights, at some cost to left/right accuracy. This cost should be largest in animals that violate frequently, and it may therefore contribute to the across-animal variability in Fig 6, including the smaller gains in high-violation animals. Future models could remove this constraint by giving the decision to violate and the left/right choice separate parameters (e.g., a nested logit), or by adding a parameter that controls how strongly evidence strength influences the probability of violating.

Moreover, our model assumes stationary behavioral weights across trained sessions, although prior work has shown that these weights evolve within and across sessions during learning [2, 13]. Prior work has also identified discrete latent states associated with distinct behavioral strategies and neural circuits within sessions [3, 14–16]. Consistent with fluctuating behavioral states, we found that the impact of violations varied across sessions (Fig 6d). Extending our approach to dynamic or latent-state models could help determine how violations relate to learning and fluctuations in task engagement.

Finally, beyond their behavioral effects, violations may also contribute to unexplained variability in neural activity. Incorporating violation history into neural analyses could help distinguish changes in task engagement from sensory and decision-related signals. Additionally, despite not reaching significance, animals with higher violation rates during fixation shaping tended to have higher post-training violation rates (S5 Fig a), suggesting that individual differences in violation propensity may persist across training. Therefore, refining training curricula to adaptively scaffold fixation demands may help minimize violations and improve overall task performance [17].

## Conclusion

In summary, this work highlights the importance of explicitly modeling violations in freely-moving perceptual decision making tasks. By extending a traditional binary model to account for these events, we reveal how recent trial history shapes performance. Moving forward, incorporating violations into both behavioral and neural analyses, while simultaneously designing training paradigms that limit their occurrence, offers a path toward more comprehensive and interpretable models of decision-making.

## Supporting information

**S1 Fig. Explanation, documentation and correction of errors in previously published data.** (a): Hit (lime green) and violation (yellow) data over sessions from the published dataset for three example animals showing the truncation of violation tracking at session 200. The gray bars at the top indicate the curriculum stage for the session. (b): State-machine logic that produced errors in mislabeling violations due to an animal not initiating a new trial within 200 seconds of the trial being ready. In the new dataset, these events are dropped. (c): Alignment between old (orange, dashed) and new (blue, solid) datasets with respect to hit rate for an example animal. (d): As in (c) but for trial counts. Note that trial counts are higher after session 200 (black dashed line) due to violation trials now being tracked. (e): Difference in the number of sessions (new - old) for each animal; sessions in the new dataset are calendar days. (f): As in (e) but for the mean number of trials per session. (g): As in (e) but for the mean session violation rate over sessions before 200, in percentage points.

**S2 Fig. Stimulus pairs sets for each animal**. Each square represents a stimulus pair (*s_A_*, *s_B_*) used in training stage 4 for a given animal. 11 of 16 animals had psychometric stimulus sets. The size of each square represents the number of trials the stimulus pair was presented relative to the entire dataset. Gray dashed line indicates decision boundary.

**S3 Fig. Trained window for each animal over sessions**. Lime green solid line represents 21 day rolling hit rate. Green horizontal dashed line indicates a minimum hit threshold of 72.5%. Light green vertical line indicates the last crossing from low to high of the hit threshold when an animal is “trained”. Yellow solid line represents 7 day rolling violation rate. Yellow horizontal dashed line represents a maximum violation threshold of 50%. Magenta vertical dotted line represents crossing of violation threshold at end of training (not applicable to all animals). Gray shading indicates sessions that are included in trained dataset given hit and violation thresholding.

**S4 Fig. Simulated example of creating exponentially filtered violation history**. (a): Exponential filter with a time constant (*τ*) of 4. (b): Filter kernel in (a) applied to previous violation history over trials. Violation events are marked with red vertical lines, session boundaries are marked with black dashed lines and filter output is in gray. Note the filter resets at the beginning of a session and is scaled between 0 and 1 across all sessions.

**S5 Fig. Training history does not account for trained violation rate**. Each point is one animal (N = 16); colors distinguish animals and match Fig 1f. Violation rates are animal means of session percentages. Lines show ordinary least-squares fits across animals; correlations are Pearson and uncorrected for multiple comparisons. (a): Mean session violation rate during stage 1 (fixation growth) versus mean trained violation rate. (b): Number of stage 1 sessions versus trained violation rate. (c): Sessions to trained criterion (last crossing of the 72.5% rolling hit rate; S3 Fig) versus trained violation rate.

**S6 Fig. Violations are structured within a session, and short-range clustering is not driven by session boundaries.** In (a)-(c), gray lines are individual animals (N = 16) and yellow lines are the mean *±* SEM across animals. (a): Violation rate across session progress, with each session divided into ten equal bins of trials. No significant linear trend was observed (slope = 0.10 percentage points per bin, p = 0.25). (b): Violation rate aligned to session start (trials 1-20). (c): Violation rate aligned to session end (trials *−*20 to *−*1; *−*1 = final trial). (d): Mean within-session violation autocorrelation (lags 1-20) for full sessions (yellow) and for sessions with the first and last 10 trials removed (gold). Shaded bands show the 2.5th-97.5th percentile envelope of the null distribution from 10,000 within-session permutations (★ = *p <* 0.05, *•* = *p ≥* 0.05). Lags 1-17 and 19 are significant for full sessions, and lags 1-7 after trimming.

**S1 Table. Feature design details.** Label and description of the features used to create design matrices in logistic regression modeling experiments. * indicates baseline model features.

## Acknowledgments

We thank Alex Riordan for initial conversations that helped shape this project, and together with Victor Geadah for continued discussions throughout the work. We also thank the Brody Lab animal technicians who trained the animals and supported data collection.

